# Functional diversity of extant island bird endemics and the contribution of *in situ* radiations

**DOI:** 10.64898/2026.12.07.771945

**Authors:** Jan Bernhard Kalusche, Luís Valente, Christian Hof, Susanne A. Fritz

**Author notes:** Corresponding author: Jan Bernhard Kalusche.

## Abstract

**Aim:** Endemic species are central to island biodiversity, but their species richness alone does not reveal how much functional diversity they represent. We assess the functional diversity represented by archipelago endemics and the subset derived from in situ radiations, globally and within archipelagos.

**Location:** Islands worldwide, including 36 focal archipelagos.

**Time period:** Present day.

**Major taxa studied:** Extant native island birds.

**Methods:** We quantified functional richness and functional dispersion using eight body-size-adjusted morphological traits for 4,415 native island bird species, including 1,917 archipelago endemics and 171 endemics derived from documented oceanic island radiations. We compared endemics and radiation-derived endemics with richness-matched random samples from the full native island bird and archipelago-endemic pools, respectively. We analysed all birds and passerines separately, globally and within archipelagos. Sensitivity analyses examined body-size treatment and included extinct species from three selected archipelagos.

**Results:** Globally, archipelago endemics had significantly lower functional richness and dispersion than expected across all birds; neither metric differed significantly from expectations among passerines. Radiation-derived endemics had significantly lower values of both metrics in both groups. All significant local deviations in the main analysis indicated lower functional diversity, with fewer deviations among passerines. Globally, functional dispersion of radiation-derived passerines was significantly lower only after body-size adjustment and no longer differed significantly after extinct species were included. Among all birds, endemic functional richness remained below the null mean in all three archipelagos after extinct species were added, significantly so in Hawaii.

**Main conclusions:** Endemic passerines span much of the native passerine trait space in the ordination, while across all birds endemics occupy less trait space than expected given their species richness. The Hawaiian results suggest that the extinctions considered here cannot fully explain this restriction. In situ radiations can dominate local endemic avifaunas while adding many species within particular parts of global trait space.

## Introduction

Endemic species often constitute a large fraction of island avifaunas (Matthews et al., 2022; Soares et al., 2022). Functional diversity describes variation in traits associated with resource use, movement and tolerance of environmental conditions (Bauer et al., 2021). These traits provide an ecological basis for comparing assemblages beyond their species richness and composition (Dehling et al., 2014). For island birds, we ask how much of this diversity is represented by endemics, both within archipelagos and across islands worldwide. Many island endemics have gone extinct following human arrival, and many of the island endemics that remain today are threatened. Their loss could remove distinctive combinations of functional traits (Matthews et al., 2022).

The high prevalence of endemic species on islands reflects the combined effects of geographical isolation, colonisation history and opportunities for local diversification (Losos & Ricklefs, 2009). Much evolutionary research has focused on adaptive radiations, in which a lineage diversifies into species that differ ecologically and often occupy distinct niches (Illera et al., 2024; Stroud & Losos, 2016). Other radiations involve primarily geographical divergence, with less ecological differentiation among descendant species (Rundell & Price, 2009). The subset of endemics derived from in situ radiations is therefore of particular interest: radiations may add species with similar traits or generate substantial functional differentiation within an archipelago.

While the diversification of species on islands has been extensively studied from phylogenetic and taxonomic perspectives, evolutionary divergence and the functional diversity retained by surviving species are distinct aspects of island biodiversity (Matthews et al., 2024; Triantis et al., 2022). For example, Dufour et al. (2024) investigated evolutionary trajectories of extant and prehistorically extinct island endemics relative to reconstructed ancestral trait values. They found evidence of endemic lineages evolving towards less common trait combinations, including more distinct body sizes. Other studies have shown that anthropogenic extinctions have led to disproportionate losses in avian functional diversity, particularly among island endemics (Matthews et al., 2024; Sayol et al., 2021). The functional diversity of present-day assemblages therefore reflects both the diversification of island lineages and the selective loss of their descendants (Matthews et al., 2026).

Morphological traits are measurable proxies for aspects of resource use and locomotion (Tobias et al., 2022). In birds, variation in bill dimensions, body size and wing and leg morphology is associated with feeding ecology and movement (Pigot et al., 2020; Ponti et al., 2025). Dispersal-related wing traits are also associated with the occurrence of mainland birds on remote oceanic islands (Bastidas-Urrutia et al., 2025). We use functional diversity here to describe variation in these ecologically relevant morphological traits. Species can be represented in a multidimensional trait space, where their positions reflect combinations of measured traits. Functional richness measures the volume occupied by an assemblage (Villéger et al., 2008), while functional dispersion describes the spread of its trait distribution (Mammola & Cardoso, 2020). Comparisons with equally species-rich samples from a defined species pool then account for the dependence of functional diversity on species richness (Maire et al., 2015; Villéger et al., 2008).

Previous studies have examined how endemic, other native and introduced species contribute to functional diversity in spider and beetle assemblages in the Azores (Whittaker et al., 2014), and how extinctions and introductions alter bird functional diversity across oceanic islands (Soares et al., 2022). Trait-based island biogeography has also compared how different biogeographical and endemism categories occupy functional trait space, for example in island floras (Barajas Barbosa et al., 2023). These studies provide a basis for comparing the functional contribution of endemic birds across archipelagos and, within their endemic avifaunas, the contribution of species derived from in situ radiations. Global trait and range datasets now make such comparisons possible for birds worldwide (BirdLife International, 2025; Tobias et al., 2022).

In this study, we analyse the functional diversity of extant native bird assemblages on islands worldwide and within 36 archipelagos. We focus on the functional diversity retained by native island birds following historical extinctions. We ask how much of the functional diversity of native island birds is represented by archipelago endemics and test the expectation that the subset derived from in situ radiations contributes disproportionately to endemic functional diversity. We compare the functional richness and dispersion of endemics with equally species-rich samples from the corresponding pool of native island birds. Radiation-derived endemics are compared with samples of the same species richness from the corresponding pool of archipelago endemics. We analyse all birds and passerines separately, because passerines comprise most endemics in our dataset and allow comparison within a single major avian lineage. Finally, we assess sensitivity to alternative treatments of body size and to the inclusion of selected documented extinct species from three well-studied archipelagos.

## Methods

### Bird distribution data

We compiled island bird distributions from the Island Bird Dataset of Bastidas-Urrutia et al. (2025), which combines BirdLife range maps from 2018 and eBird records from 2020 (Sullivan et al., 2009) with island information from Weigelt et al. (2013). We supplemented these lists with island-level records from the Global Biodiversity Information Facility (GBIF; see references for GBIF datasets in the Supporting Information). Archipelago boundaries followed the biogeographical and spatial definitions of Weigelt et al. (2013), cross-referenced with the Global Island Database (Sayre et al., 2019; USGS, 2018) and GIFT (Weigelt et al., 2020; Fig. S1). All processing and analyses used R 4.6.1 (R Core Team, 2026).

We included native resident or breeding birds, whether confined to islands or also occurring on continental landmasses, but excluded marine species. Our additions comprised 30 species and 3,472 records, including records for 611 islands absent from the source dataset. The resulting distribution dataset contained 5,153 native species and 187,100 species–island records across 4,324 islands. Data sources, species inclusion criteria and the spatial matching procedure are detailed in the Supplementary Methods; Fig. S2 shows native species richness and archipelago endemism.

We defined archipelago endemics as species native to and resident within a single archipelago, with no breeding populations on continental landmasses. This includes species confined to one island and those inhabiting several islands within the same archipelago, but excludes species with native populations in more than one archipelago. Endemic status was verified using BirdLife distribution maps (BirdLife International, 2025), Birds of the World (2025), and regional literature (Supplementary Methods and Supplementary References). Archipelago-level species counts are given in Table S1. Species delimitation and endemism followed BirdLife taxonomy, consistent with the BirdLife-aligned AVONET data. IOC names were used to match records across taxonomic sources.

We identified radiations using the oceanic-island compilation of Illera et al. (2024), supplemented by phylogenetic, taxonomic and biogeographical literature. A radiation was defined as a monophyletic group of at least two species that arose through insular cladogenesis. We included groups with strong or moderate evidence of in situ divergence under the classification of Illera et al. (2024), based primarily on phylogenetic topology and node support. Adaptive differentiation was not required; we therefore included both adaptive and non-adaptive radiations.

A species was classified as a radiation-derived archipelago endemic (AR endemic) if it belonged to one of these radiations and met the archipelago-endemism definition above. Radiation membership was established for the entire clade, independently of how many of its species occurred in a focal archipelago. Thus, one or two locally occurring species could qualify as AR endemics of a given archipelago even if the radiation they belong to is not exclusive to the focal archipelago. The classification identified extant AR endemics in 25 archipelagos, including 22 of the 36 focal archipelagos. We applied the same classification in the sensitivity analyses including extinct species; no local AR assemblage was assigned for New Zealand. Archipelago-level counts are provided in Table S2; species assignments, radiation identifiers and supporting evidence are provided in the electronic supplementary data.

We analysed bird assemblages globally and within 36 focal archipelagos. Analyses were conducted separately for all native island birds and for passerines (Passeriformes), which comprised most of the archipelago-endemic species in the dataset.

### Functional trait data

We obtained species-level morphological measurements from AVONET (Tobias et al., 2022). The eight external traits were bill length measured along the culmen from tip to skull, bill length between the tip and the anterior edge of the nares, bill width, bill depth, tarsus length, wing length, Kipp’s distance and tail length. Both bill-length measurements were retained to capture variation in total bill length and in the length of the bill anterior to the nares, as in previous multivariate analyses of avian morphology (Pigot et al., 2020; Dufour et al., 2024). Hand-wing index and secondary-feather length were omitted because they can be calculated from wing length and Kipp’s distance. Body mass was used to adjust the external traits for allometry and was not included as an additional variable in the main principal component analysis (PCA).

Both global and archipelago-level analyses used species with values for all eight external measurements and body mass. Records in which wing length, Kipp’s distance and tail length were all set to the artificial value 0.1 were treated as missing and excluded. The final dataset contained 4,415 extant native bird species, including 1,917 archipelago endemics and 171 AR endemics. The passerine dataset contained 2,466 species, including 1,175 archipelago endemics and 133 AR endemics.

Body mass and all eight external measurements were log₁₀-transformed. We then adjusted each external trait to a common reference mass to compare morphological proportions while accounting for allometric scaling (Lleonart et al., 2000). Pooled size corrections can obscure differences in allometric relationships among groups (McCoy et al., 2006). We therefore fitted a separate linear mixed-effects model for each trait across all birds. Each model included taxonomic order as a fixed factor, centred log₁₀ body mass as a fixed covariate, and order-specific random slopes without random intercepts (lme4; Bates et al., 2015). The reference was the mean log₁₀ body mass across all species with complete data. Each log-transformed trait value was adjusted as follows:

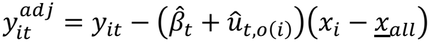

Here, *y_it_* = *log*_10_(*T_it_*) denotes the log₁₀ transformation of the external measurement T for trait t in species i, *x_i_* = *log*_10_(*M_i_*) is its log₁₀ body mass, and *<u>x</u>_all_* is the mean log₁₀ body mass across all birds in the analysis. The allometric slope combines the common slope *β̂*_*t*_ and the deviation *û_t,o_*_(_*_i_*_)_ for the species’ taxonomic order *o*(*i*). For passerines, each log-transformed trait was regressed on centred log₁₀ body mass within Passeriformes and adjusted to the mean log₁₀ mass of that dataset:

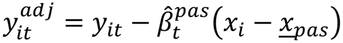

Here, 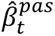 is the passerine slope and *<u>x</u>_pas_* is the mean log₁₀ body mass of passerines with complete data. Each adjusted trait value equals the fitted value at the reference mass plus the species’ residual. For all birds, this preserves morphological differences among orders at the same mass; using residuals alone would remove those differences. Adjusted measurements remained on the log₁₀ scale. Regression estimates and trait–mass correlations before and after adjustment are reported in Table S3.

### Construction of functional trait space and diversity indices

We constructed separate global functional trait spaces for all native island birds and for passerines using the eight allometrically adjusted measurements. Within each dataset, traits were centred to a mean of zero and scaled to unit variance before PCA. All assemblages within a dataset used the coordinates from this global PCA, so diversity estimates and ordination figures referred to the same trait space.

We compared PCA spaces with two to eight axes using the mean squared deviation (mSD) between pairwise Euclidean distances in each reduced space and the full standardised trait space. Reduced-space distances were rescaled to the maximum distance in the full space following Maire et al. (2015). We also counted archipelagos meeting the species-richness requirement for functional richness: at least one more species than the number of dimensions (see below).

We retained five axes, which explained 95.73% of trait variance for all birds and 94.34% for passerines, balancing distance preservation with the number of available archipelago comparisons. The minimum of six species was met by the endemic subsets of 31 assemblages when all birds were analysed and 25 when only passerines were analysed. The corresponding numbers for AR endemics were nine and eight. Additional geometric requirements are described below. Dimensionality diagnostics are reported in Table S8, and trait loadings and explained variance in Tables S4 and S5. Ordination figures display PC1 and PC2; diversity estimates use PC1–PC5. Archipelago-level ordinations are shown in Figs S3 and S4.

We quantified the extent of occupied trait space and the dispersion of species within it. Functional richness (FRic) is the volume of the convex hull enclosing an assemblage in multidimensional trait space (Mason et al., 2005; Villéger et al., 2008), calculated using BAT (Cardoso et al., 2015). In five dimensions, the species must occupy at least six distinct positions that span the five-dimensional space. FRic describes the outer extent of the assemblage and is therefore sensitive to species at its boundary.

Functional dispersion (FDis) was estimated from a Gaussian kernel hypervolume representing the distribution of species in trait space (Blonder et al., 2018; Mammola & Cardoso, 2020). We gave species equal weight and selected bandwidths separately for each PCA axis using Silverman’s rule (Silverman, 1986). We calculated FDis as the mean Euclidean distance of points sampled from the hypervolume to its centroid, using the divergence option in BAT. This measure describes the spread of the estimated trait distribution, rather than distances of individual species to an assemblage centroid. The calculation required at least three species. A fixed random seed ensured reproducible estimates for identical species sets.

We calculated both indices globally and for archipelago endemics and AR endemics within each of the 36 focal archipelagos, using the corresponding global trait space for all birds or passerines.

### Null models and comparisons

We compared the functional diversity of endemics with random samples containing the same number of species (Maire et al., 2015; Whittaker et al., 2014). Archipelago endemics were compared with samples from the full pool of native island birds, and AR endemics with samples from the full pool of archipelago endemics. Global comparisons used the corresponding global pool; comparisons within each archipelago used its local pool. We analysed all birds and passerines separately (Table S6). The global reference pools for archipelago endemics contained all 4,415 native island bird species or all 2,466 native island passerines with complete trait data. The global reference pools for AR endemics contained all 1,917 archipelago-endemic birds or all 1,175 archipelago-endemic passerines with complete data for all traits, including species endemic to island systems outside the oceanic-island radiation inventory.

For each eligible comparison, we generated 1,000 random assemblages with the observed species richness. Sampling was without replacement within each draw; species could be selected again in subsequent draws. We calculated FRic and FDis for each assemblage and retained draws that met the requirements above and yielded finite estimates. The electronic supplementary data report observed and reference-pool richness, the proportion of the pool sampled, the null mean and standard deviation, the empirical 2.5th and 97.5th percentiles, and the proportion of retained draws.

We expressed deviations from the null expectation as standardised effect sizes (SES), calculated as the observed value minus the null mean, divided by the null standard deviation. Significance was determined from the empirical null distribution: values below its 2.5th percentile or above its 97.5th percentile were classified as significant. Lower- and upper-tail probabilities included a one-count correction (Phipson & Smyth, 2010); two-sided p-values were twice the smaller tail probability, capped at one.

Comparisons were unavailable when the metric requirements were not met, fewer than two finite null estimates were obtained, or the null standard deviation was zero or undefined. This included cases in which the observed subset contained the entire reference pool, leaving no variation in species composition among random assemblages. The reasons for unavailable comparisons and the corresponding null-distribution statistics are provided in the electronic supplementary data.

### Sensitivity analyses: body size treatment

To assess sensitivity to body-size treatment, we repeated the analyses in two alternative trait spaces using the same extant species and five PCA axes. One included the eight unadjusted external measurements and body mass as a ninth trait; the other included only the eight unadjusted measurements. Both alternatives used untransformed measurements, centred and scaled before PCA, and retained size-related variation in external morphology. Species-richness matching and inference followed the main analysis.

### Sensitivity analyses: extinct species

We assessed sensitivity to documented extinct species using morphological data from AVOTREX (Sayol et al., 2024). We compared trait coverage across the 36 focal archipelagos and selected Hawaii, New Zealand and the Society Islands based on the availability of directly measured external morphology. Within these archipelagos, we reviewed candidate species for extinction status, historical distribution and the availability of suitable morphological data. Scenario S1 added 32 extinct species, including 26 passerines, with directly measured external morphology. Scenario S2 comprised 110 extinct species in total (55 passerines), including additional species for which AVOTREX provided estimates of external measurements based on skeletal data (Table S7). We allowed imputed body masses provided in the database in both scenarios and recorded the sources of body mass and external measurements separately. We excluded from S2 nine moa records with artificial wing-length values of 0.1, four marine species and five endemic species with insufficiently documented external morphology. Records outside the three focal archipelagos were not reviewed for inclusion in the sensitivity analyses. Species-level decisions are listed in the electronic supplementary data, with additional exclusions described in the Supplementary Methods.

We adjusted the external traits of extinct species using slopes and reference masses estimated from extant species; for orders absent from the extant data we used the common extant slope. Within each scenario, we refitted the global trait spaces for all birds and for passerines with the selected extinct species included. We then compared extant-only assemblages and assemblages including extinct species within the same scenario-specific trait space, both globally and in the three focal archipelagos. In the global sensitivity analyses, extinct species were added only from these three archipelagos.

## Results

### Global functional trait space

The main axes of morphological variation differed between all birds and passerines (Fig. 1). In all birds, PC1 was most strongly associated with bill measurements and PC2 with wing length, Kipp’s distance and tail length. In passerines, wing length, bill width and Kipp’s distance contributed most strongly to PC1, and the two bill-length measures to PC2 (Tables S4 and S5). Both ordinations also contrasted tarsus length with wing length and Kipp’s distance: their loading vectors pointed in opposing directions across PC1 and PC2, rather than along either axis alone (Fig. 1d,h). Together, PC1 and PC2 explained 59.2% of trait variance in all birds (35.0% and 24.2%, respectively) and 54.7% in passerines (29.1% and 25.6%).

**Figure 1.**
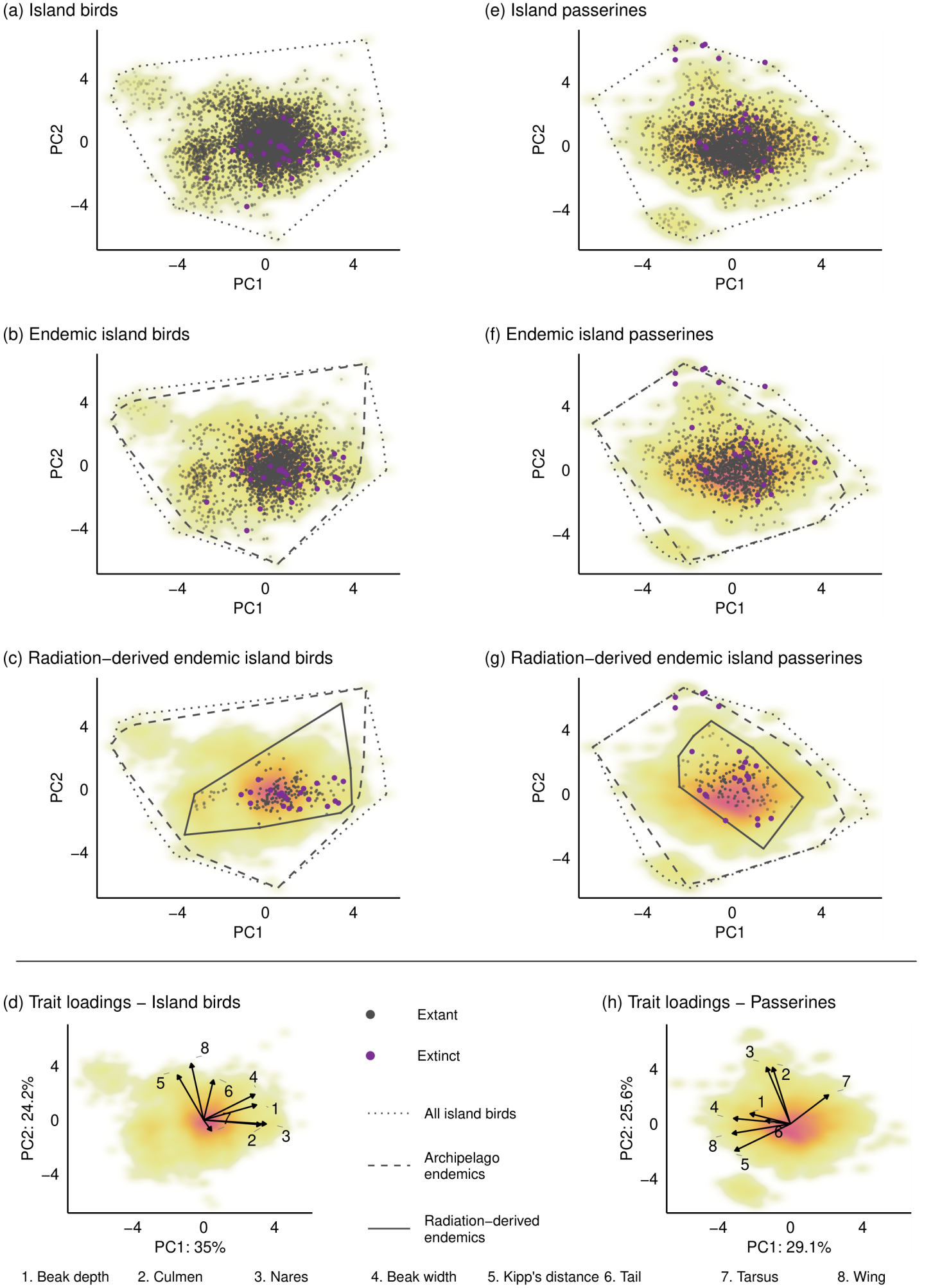
Global functional trait space of extant native island birds and passerines. Separate PCAs of eight allometrically adjusted morphological measurements are shown for all birds (a–d; n = 4,415) and passerines (e–h; n = 2,466). Panels show native island birds (a,e), archipelago endemics (b,f; 1,917 and 1,175 species) and radiation-derived endemics (c,g; 171 and 133 species). Numbered vectors in d and h show trait loadings, with the trait key below. Background shading represents extant species density in each projection. Grey points indicate extant species; purple points show selected extinct species with directly measured external morphology (S1), projected onto the extant PCA for visualisation. The fitted PCA, density surfaces, hulls and main diversity estimates use extant species only. Dotted, dashed and solid outlines delimit the two-dimensional convex hulls of native birds, archipelago endemics and radiation-derived endemics, respectively. PC1 and PC2 explain 59.2% of variance in all birds and 54.7% in passerines; diversity estimates use PC1–PC5.

Archipelago endemics were concentrated in densely occupied regions of the global PCA projections but also extended towards their margins, both among all birds and among passerines (Fig. 1b,f). AR endemics occupied a smaller portion of these projections (Fig. 1c,g).

In the global analysis of all birds, archipelago endemics occupied significantly less functional trait space (FRic: SES = −2.55, p = 0.008) and had significantly lower functional dispersion (FDis: SES = −6.62, p = 0.002) than equally species-rich samples of native island birds (Table 1). Endemic passerines did not differ significantly from their reference samples in either trait-space extent (FRic: SES = +0.79, p = 0.458) or dispersion (FDis: SES = −0.23, p = 0.833).

**Table 1.**
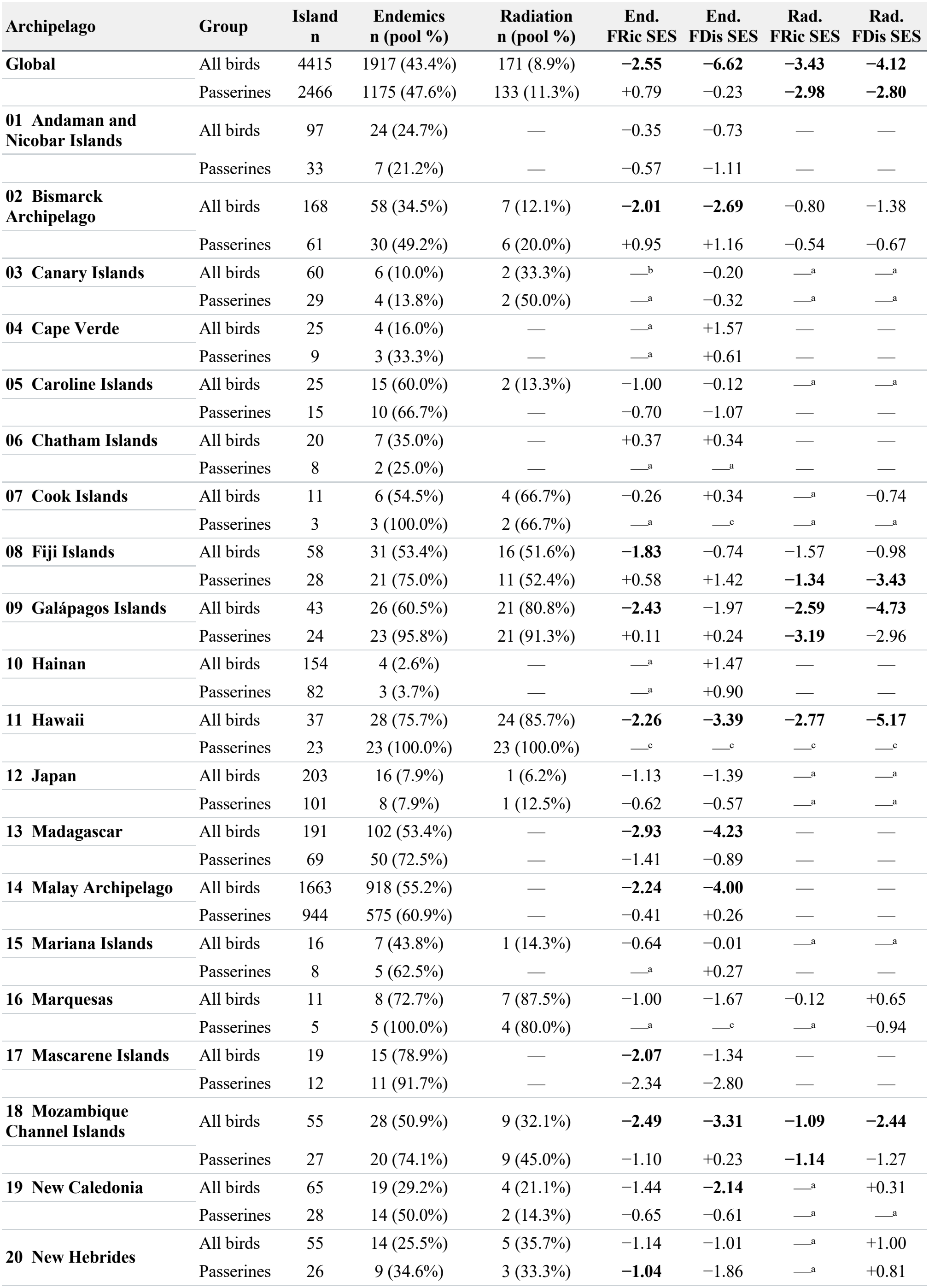
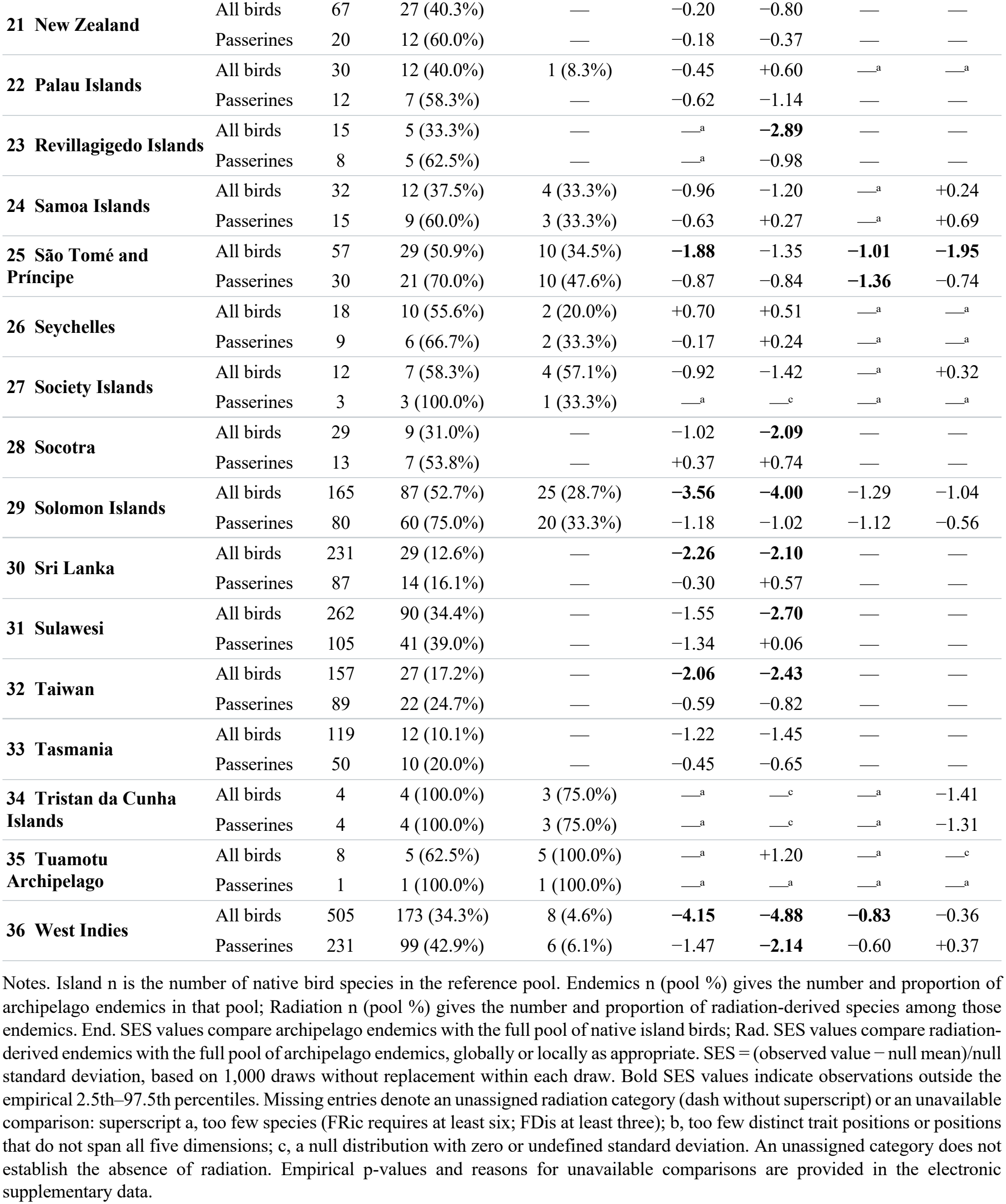
Present-day functional diversity of archipelago-endemic and radiation-derived endemic birds. Standardised effect sizes (SES) of functional richness (FRic) and kernel-based functional dispersion (FDis) in five-dimensional, allometrically adjusted trait space, globally and within 36 focal archipelagos.

AR endemics occupied significantly less functional trait space and had lower functional dispersion than equally rich samples of archipelago endemics. This pattern occurred both among all birds (FRic: SES = −3.43, p = 0.002; FDis: SES = −4.12, p = 0.002) and among passerines (FRic: SES = −2.98, p = 0.002; FDis: SES = −2.80, p = 0.004; Table 1).

### Functional diversity of endemics within archipelagos

Within archipelagos, when all birds were analysed, endemics occupied a significantly smaller trait space (i.e. lower functional richness) than expected in 13 of 30 available comparisons and had lower functional dispersion in 13 of 35 (Fig. 2a; Table 1). Both measures were lower than expected in Hawaii (FRic: SES = −2.26; FDis: SES = −3.39), Madagascar (−2.93; −4.23), the Solomon Islands (−3.56; −4.00), and the West Indies (−4.15; −4.88), among others. No archipelago had significantly greater endemic trait-space extent or dispersion than expected.

**Figure 2.**
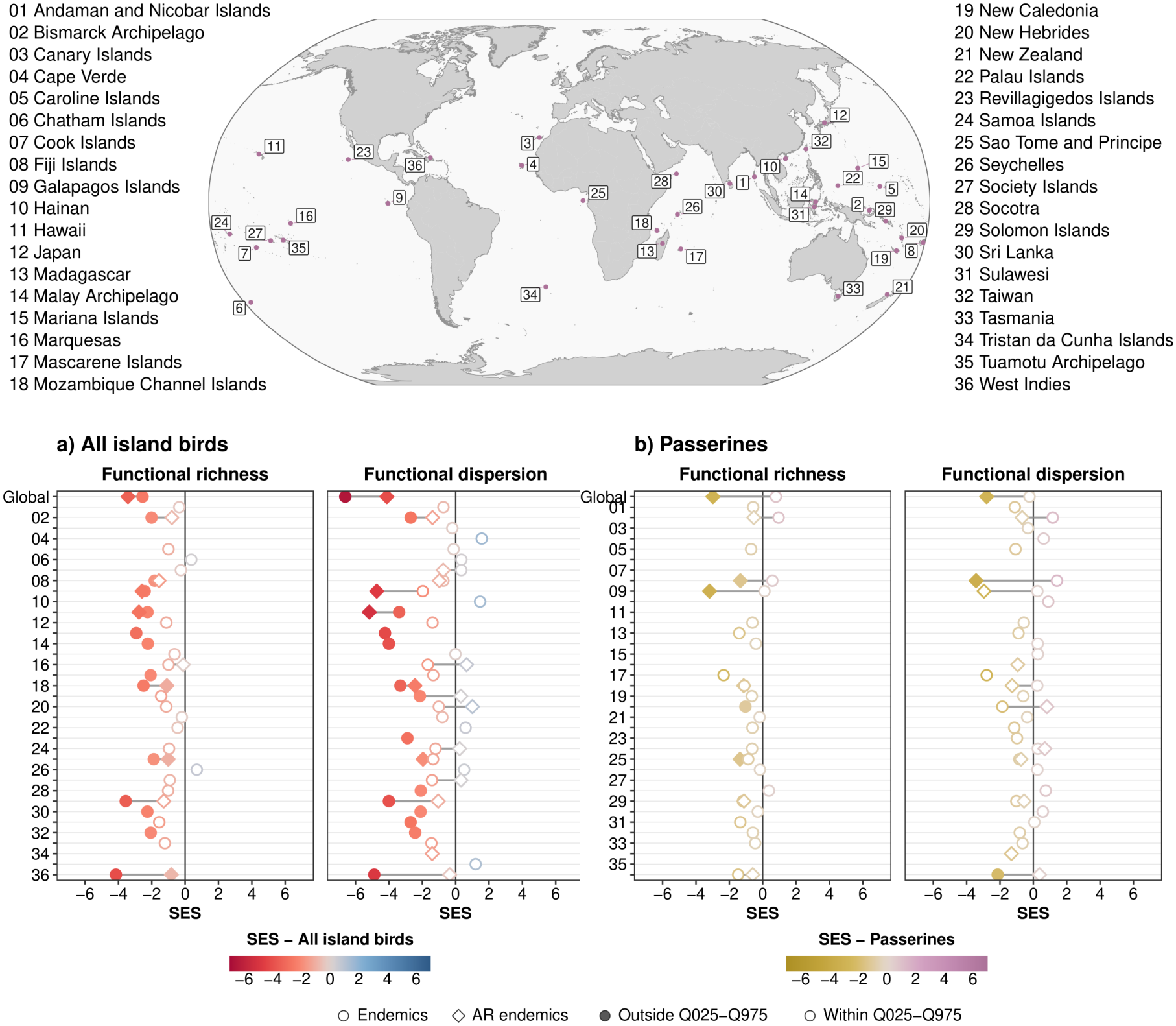
Functional diversity of extant archipelago-endemic and radiation-derived endemic birds. Standardised effect sizes (SES) for functional richness (FRic) and kernel-based functional dispersion (FDis) are shown for (a) all birds and (b) passerines in their respective five-dimensional, allometrically adjusted PCA spaces. The vertical axes show the global comparison and 36 focal archipelagos; numbered locations correspond to the map and Table 1. Circles compare archipelago endemics with native island birds, and diamonds compare radiation-derived endemics with archipelago endemics. Colour represents SES, with separate scales for all birds and passerines. The vertical reference line marks SES = 0. Filled symbols indicate observed values outside the empirical 2.5th–97.5th percentiles of 1,000 random assemblages with the same species richness; open symbols indicate values within this interval. Missing symbols denote unavailable comparisons, with reasons given in Table 1.

Endemic passerines occupied significantly less trait space than expected in one of 24 available comparisons (New Hebrides: FRic SES = −1.04, p = 0.004), and had lower functional dispersion in one of 29 (West Indies: FDis SES = −2.14, p = 0.044; Fig. 2b; Table 1). The remaining available comparisons showed no significant difference from the null expectation.

### Functional diversity of radiation-derived endemics within archipelagos

Among all birds, AR endemics occurred in 22 focal archipelagos. They occupied significantly less trait space than expected in five of nine available comparisons and had lower functional dispersion in four of 15 (Fig. 2a; Table 1). Trait-space extent was lower than expected in the Galápagos Islands, Hawaii, the Mozambique Channel Islands, São Tomé and Príncipe, and the West Indies. Dispersion was also lower in all of these except the West Indies. In Hawaii, the corresponding effect sizes were −2.77 for FRic and −5.17 for FDis. No comparison showed significantly greater diversity than expected. In the Tuamotu Archipelago, all five archipelago endemics, including the single endemic passerine, were radiation-derived (Table 1).

Radiation-derived endemic passerines occurred in 19 focal archipelagos. They occupied significantly less trait space than expected in four of seven available comparisons (Fiji Islands, Galápagos Islands, Mozambique Channel Islands, and São Tomé and Príncipe), and had lower functional dispersion in one of 11 (Fiji Islands; Fig. 2b; Table 1). No comparison showed significantly greater diversity than expected. In Hawaii, all 23 native passerines included in the analysis were archipelago endemics derived from radiations. Radiations therefore accounted for the entire native passerine trait space. In both null models, sample size equalled the size of the reference pool, so species composition could not vary and no SES could be calculated.

### Sensitivity to body-size treatment

In the global analysis of all birds, archipelago endemics occupied significantly less trait space than expected after allometric adjustment (FRic SES = −2.55, p = 0.008; Table 1) and when using unadjusted external measurements alone (SES = −3.62, p = 0.002; Fig. S10), but not when body mass was included with the unadjusted measurements (SES = −1.74, p = 0.178; Fig. S9). AR endemics had significantly lower functional richness and dispersion under both alternatives, as in the main analysis. The corresponding ordinations for the two alternatives are shown in Figs S7 and S8.

Globally, archipelago-endemic passerines showed no significant difference from their reference samples under either alternative, consistent with the main analysis. For radiation-derived endemic passerines, FDis SES was −2.80 (p = 0.004; Table 1) after allometric adjustment, compared with −1.76 (p = 0.054; Fig. S9) when unadjusted measurements included body mass and −1.72 (p = 0.064; Fig. S10) when they did not. Both alternatives also showed significantly greater local functional dispersion for endemic passerines in the Bismarck Archipelago and for AR endemics in New Caledonia when all birds were analysed (Figs S9 and S10). Neither local comparison was significant in the allometrically adjusted analysis.

### Sensitivity to documented extinct species

In Hawaii, archipelago endemics in the all-bird analysis occupied significantly less trait space than expected both with and without extinct species, in agreement with the main analysis of extant species only (Fig. 3; Table 2). Within S1, FRic SES changed from −2.22 to −3.59; within S2, it changed from −2.29 to −4.01. The two extant-only values were obtained from separately fitted scenario-specific PCA spaces. Functional dispersion also remained significantly lower than expected in both scenarios. Hawaiian AR endemics occupied significantly less trait space than expected with and without extinct species in both scenarios, and their functional dispersion remained significantly lower than expected in S1. For Hawaiian AR endemics, FDis SES changed from −5.09 to −1.52 in S2, and dispersion did not differ significantly from the null expectation after extinct species were included (p = 0.156). Comparisons for Hawaiian archipelago-endemic passerines were unavailable in both scenarios. For radiation-derived endemic passerines, comparisons became possible after the inclusion of extinct species in S2, with neither functional richness (SES = +1.47, p = 0.100) nor functional dispersion (SES = +0.75, p = 0.501) differing significantly from null expectations.

**Figure 3.**
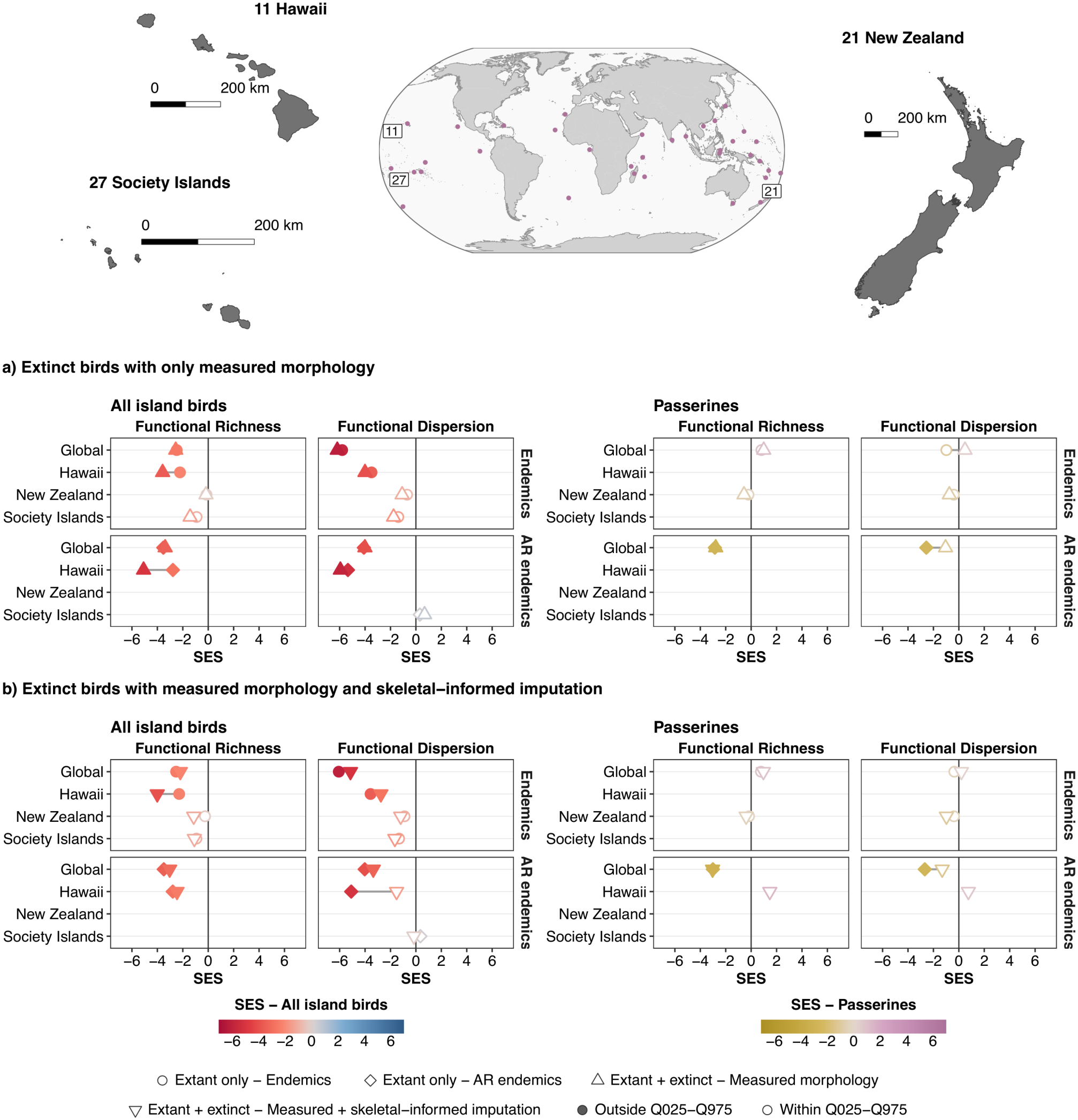
Sensitivity of island bird functional diversity to the inclusion of selected documented extinct species. Maps identify and show enlarged views of Hawaii, New Zealand and the Society Islands. Panels show standardised effect sizes (SES) for functional richness (FRic) and kernel-based functional dispersion (FDis), globally and within these archipelagos, separately for all birds and passerines. Panels (a) and (b) show S1 (32 extinct species, including 26 passerines, with directly measured external morphology) and S2 (110 extinct species in total, including 55 passerines, incorporating additional estimates of external morphology based on skeletal data). Within each scenario, extant-only assemblages (circles: archipelago endemics; diamonds: radiation-derived endemics) and assemblages including extinct species (upward triangles: S1; downward triangles: S2) are evaluated in the same five-dimensional PCA space for each taxonomic group. Colour represents SES, with separate scales for all birds and passerines; filled symbols indicate observed values outside the empirical 2.5th–97.5th percentiles of 1,000 random assemblages with the same species richness, and open symbols indicate values within this interval. S1 and S2 use separately fitted trait spaces. Missing symbols denote unavailable comparisons owing to insufficient species richness, insufficient distinct trait positions or positions that do not span all five dimensions, a null distribution with zero or undefined standard deviation, or an unassigned radiation category (Table 2).

**Table 2.**
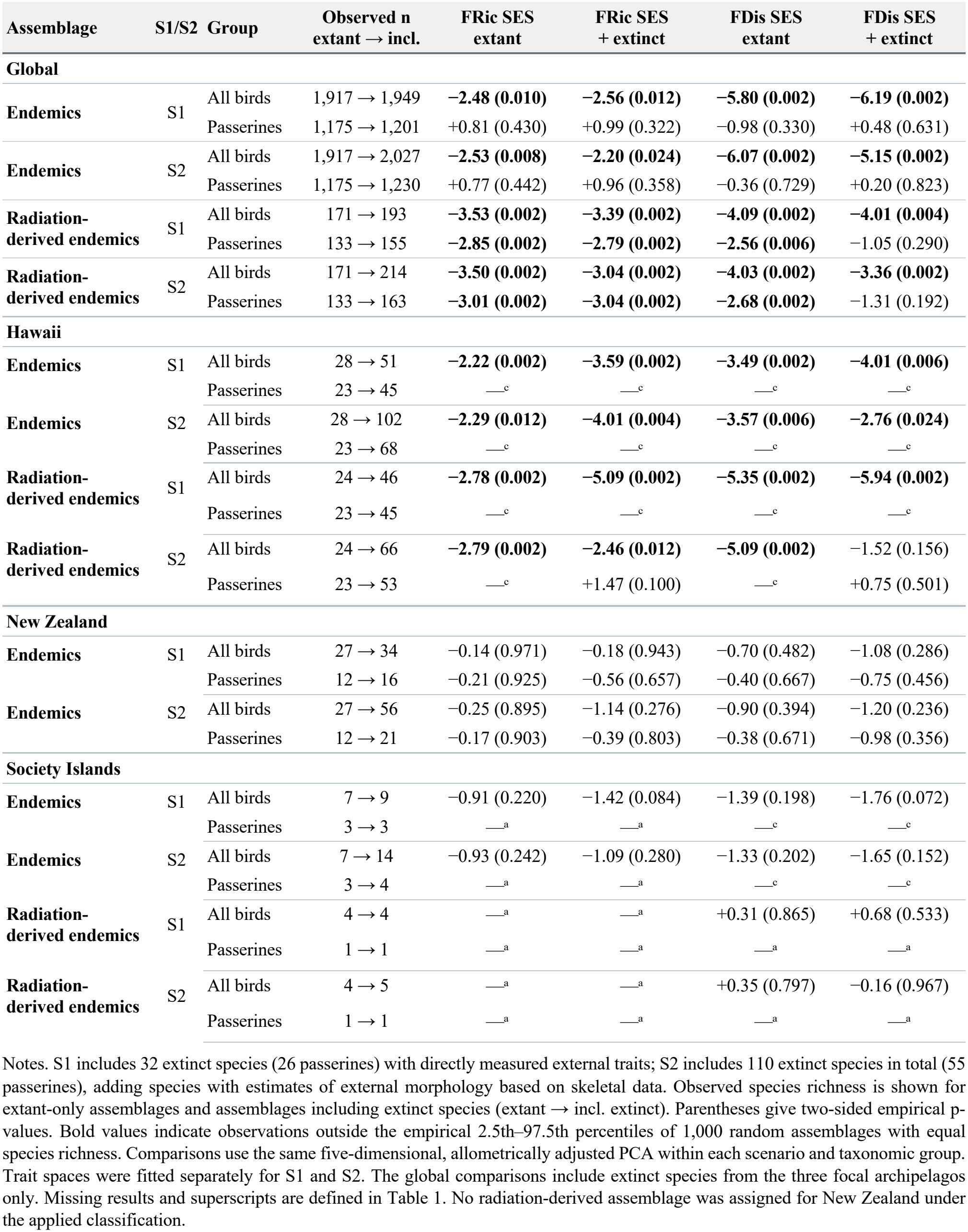
Sensitivity of functional diversity to the inclusion of selected extinct species at global and archipelago scales. Standardised effect sizes (SES) of functional richness (FRic) and kernel-based functional dispersion (FDis) under S1 and S2, for extant-only assemblages and assemblages including extinct species, globally and in Hawaii, New Zealand and the Society Islands.

In New Zealand, neither functional richness nor functional dispersion of archipelago endemics differed significantly from null expectations in either scenario, for either all birds or passerines. In the Society Islands, both metrics remained within null expectations for archipelago endemics when all birds were analysed. Among passerines, there were too few endemic species to calculate FRic, and no informative FDis null distribution could be obtained because all native passerines were archipelago endemics. Functional dispersion of AR endemics in the all-bird analysis also showed no significant difference from null expectations in either scenario. The remaining AR comparisons in the Society Islands did not meet the minimum species-richness requirements. The corresponding trait-space ordinations for the three archipelagos are shown in Figs S5 and S6.

In the global analysis of all birds, archipelago endemics and AR endemics continued to occupy significantly less trait space and had significantly lower functional dispersion than expected in S1 and S2 (Fig. 3; Table 2). Within the S2 trait space, adding extinct species shifted the endemic FRic SES from −2.53 to −2.20 and FDis SES from −6.07 to −5.15. For AR endemics, the corresponding values changed from −3.50 to −3.04 for FRic and from −4.03 to −3.36 for FDis. All remained significantly lower than expected (p ≤ 0.024).

Globally, archipelago-endemic passerines did not differ significantly from their reference samples after extinct species were included, consistent with the main analysis. Radiation-derived endemic passerines still occupied significantly less trait space than expected (S1: FRic SES = −2.79, p = 0.002; S2: SES = −3.04, p = 0.002), but their functional dispersion no longer differed significantly from the null expectation. Within S1, FDis SES changed from −2.56 for extant-only assemblages to −1.05 after extinct species were included (p = 0.290); within S2, it changed from −2.68 to −1.31 (p = 0.192; Table 2).

## Discussion

Across all birds, extant archipelago endemics occupy a narrower range of trait combinations and are less dispersed in functional space than equally species-rich samples drawn from the full pool of native island birds. This pattern is consistent with colonisation, establishment and diversification favouring particular lineages and trait combinations. Endemic passerines, however, span much of the functional space of native island passerines in the ordination (Fig. 1). Species belonging to documented radiations on oceanic islands also occupy restricted parts of the global endemic trait space of island birds, yet form most or all of the endemic avifauna in several archipelagos. Their importance to island functional diversity therefore extends beyond whether they exceed richness-based expectations.

These present-day patterns describe the functional diversity of the birds that remain on islands. Selective anthropogenic extinctions have removed functionally distinctive species, altering the outcome of colonisation and diversification (Matthews et al., 2024; Sayol et al., 2021). Extinction history is therefore part of the biological explanation for the surviving assemblages. However, in Hawaii, the functional richness of archipelago endemics remained lower than expected in the all-bird analysis after the inclusion of selected extinct species in both scenarios. This suggests that the restricted trait space of surviving Hawaiian endemics cannot be explained solely by the species losses represented in our sensitivity analyses.

Within archipelagos, when all birds were analysed, endemic birds occupied significantly less trait space or had a significantly less dispersed distribution than expected in more than a third of the available comparisons for each measure. Hawaii, Madagascar, the Solomon Islands and the West Indies illustrate this pattern (Fig. 2). Endemics in these avifaunas represent a restricted selection of the functional variation found among their native birds.

### Endemism and functional diversity

Dispersal and establishment may restrict the range of traits represented by colonising lineages. On oceanic islands, dispersal filters favour birds capable of crossing sea barriers: among species occurring on both islands and continents, assemblages on more isolated islands have higher values of dispersal-related wing traits (Bastidas-Urrutia et al., 2025). After establishment, resource availability, competition and predation can influence the evolution of feeding and locomotor traits (Grant & Grant, 2006; Ponti et al., 2025), and endemic lineages can diversify along these ecological dimensions (Stroud & Losos, 2016). In situ diversification can thus increase endemic species richness within a subset of the colonising lineages (Illera et al., 2024; Valente et al., 2020), whereas the full native avifauna also includes species with wider geographical distributions. Selective colonisation and in situ adaptation have been implicated in the assembly of island bird faunas (Triantis et al., 2022), and dispersal and environmental filtering also shape island floras (Schrader et al., 2024). These processes may explain why a species-rich endemic assemblage does not necessarily encompass the full range of traits of native island birds.

Endemic passerines span much of the native passerine trait space in the ordination (Fig. 1), representing a broad range of feeding and movement traits. Neither functional richness nor functional dispersion of endemic passerines was significantly lower than expected globally, and such deviations were rare within archipelagos. Thus, endemism corresponds less closely to a restricted part of functional space within passerines than across all birds. Dispersal and establishment may have narrowed the range of lineages in the native passerine pool (Bastidas-Urrutia et al., 2025; Triantis et al., 2022), while subsequent ecological differentiation may have spread endemic species across much of that range. The absence of the large differences in body plan separating avian orders may also help explain why endemic passerines cover much of the functional variation available within their reference avifauna.

Bill dimensions capture differences in resource use, while wing, tail and tarsus measurements describe aspects of flight and locomotion (Pigot et al., 2020; Tobias et al., 2022). These measurements represent the movement and interaction dimensions of Bauer et al. (2021), whereas physiological tolerance is less directly represented. Movement and resource acquisition are especially relevant to island assembly: they influence both the ability to reach islands and the use of habitats and resources after establishment.

Globally, endemic birds occupied significantly less trait space than expected when external measurements were adjusted for allometry and when unadjusted measurements were analysed without body mass, whereas this difference was no longer significant when unadjusted measurements and body mass were analysed together. The global distribution of radiation-derived passerines was also significantly less dispersed than expected only after allometric adjustment. The differences in endemic functional diversity therefore depend in part on how body size is represented. Dufour et al. (2024) likewise found that the tendency of island endemics to evolve towards less occupied regions of trait space was weaker after excluding the principal component associated with body size.

### Radiations and endemic functional diversity

We expected radiation-derived endemics to represent disproportionately high functional diversity within endemic avifaunas. Globally, however, endemics derived from the documented radiations occupied significantly less trait space and had significantly lower functional dispersion than expected given their species richness. In the main analysis, none of the available archipelago-level comparisons showed significantly greater trait-space extent or dispersion than expected. Radiations can therefore generate many endemic species within restricted regions of functional space.

Radiations nevertheless form much of the surviving endemic avifauna in several archipelagos. Radiation-derived species accounted for more than half of the endemic birds in eight of the 22 focal archipelagos with classified radiations, including Hawaii (24 of 28 species), the Galápagos (21 of 26) and the Marquesas (seven of eight; Table 1). Hawaiian honeycreepers are a particularly striking example of diversification in bill morphology (Lovette et al., 2002). In Hawaii, all 23 native passerines included in our analysis were endemic and radiation-derived: these lineages constituted the entire native passerine trait space. In Darwin’s finches, competition for food has been shown to drive evolutionary changes in beak size (Grant & Grant, 2006). In the Galápagos, radiation-derived endemics dominated numerically but occupied less trait space than expected from the endemic bird pool. The Galápagos result shows that extensive diversification within radiations can coexist with a wider range of traits across the full endemic avifauna.

Within a radiation, ecological differentiation can produce substantial variation in feeding or locomotor traits while remaining within a smaller part of functional space than that occupied by several distantly related lineages. Our null models draw species from the full archipelago-endemic pool and can therefore include species from several distantly related lineages. Dufour et al. (2024), who included both extant and prehistorically extinct island endemics, documented evolutionary shifts towards less occupied regions of trait space relative to reconstructed ancestors. Divergence among descendants can therefore fill regions of trait space without matching the breadth of trait variation represented by the full set of endemic lineages.

The mixture of adaptive and non-adaptive radiations in the inventory may provide another explanation for high species richness within limited regions of functional space (Illera et al., 2024). Geographical isolation can promote speciation while descendants retain similar ecological requirements, increasing the number of species more strongly than their functional differences (Rundell & Price, 2009). Sexual selection can also produce pronounced morphological differences, such as elongated tails, without implying differentiation in resource use (Andersson, 1982). Differentiation in bill morphology need not be accompanied by comparable changes in dispersal-related traits. Distinguishing these processes within individual radiations would clarify which ecological dimensions account for their functional diversity. Analysing feeding and dispersal-related traits separately would help determine whether these dimensions differ in their responses to radiation.

Our radiation classification focuses on oceanic islands, whereas the global reference pools also include endemics of other island systems. Comparing radiation-derived endemics with an exclusively oceanic-island endemic pool would show whether the global pattern persists when both groups share this geographical scope. Expanding the inventory to continental-island radiations, including Madagascar’s vangas (Reddy et al., 2012) and New Zealand’s wrens (Valente et al., 2019), would encompass a broader range of insular diversification histories. These comparisons would establish how the functional diversity of radiations varies between island systems with different geological and colonisation histories.

### Extinction and present-day functional diversity

Anthropogenic extinctions have removed functionally distinctive species from island avifaunas, reducing functional diversity (Matthews et al., 2024; Sayol et al., 2021; Soares et al., 2022). In combination with species introductions, these losses have contributed to functional homogenisation among archipelagos (Sayol et al., 2021). The functional space occupied by surviving endemics can consequently be narrower than that produced during their evolutionary history.

In Hawaii, archipelago endemics and AR endemics in the all-bird analysis continued to occupy significantly less trait space than expected after selected extinct species were included in S1 and S2. The functional dispersion of archipelago endemics also remained significantly lower than expected in both scenarios. For all-bird radiation-derived endemics in Hawaii, however, the difference in dispersion weakened and was no longer significant in S2. These results suggest that the species losses represented in our analyses cannot fully explain the restricted trait space of surviving Hawaiian endemics, although selective extinction may have contributed to the relatively low dispersion of these surviving radiation-derived assemblages. In New Zealand and the Society Islands, functional richness of archipelago endemics in the all-bird analysis was also below the null mean after the inclusion of extinct species in both scenarios, but these differences were not significant.

Globally, the functional dispersion of radiation-derived passerines no longer differed significantly from null expectations after the inclusion of selected extinct species in S1 or S2, although their trait-space extent remained significantly smaller than expected. In the global all-bird analysis, both endemic groups still occupied significantly less trait space and had significantly lower functional dispersion than expected under the null models. However, because extinct species were added from only three archipelagos, these global comparisons provide a limited test of how past extinctions affected the functional diversity of island endemics. The incomplete and uneven coverage of extinct species also limits reconstruction of the prehuman avifaunas.

Endemic passerines span much of the native passerine trait space, and radiation-derived species account for most endemic birds in several archipelagos. Conserving these species is therefore important for retaining the functional diversity represented in present-day island avifaunas. Combining these patterns with species abundances and measured interactions would help link the remaining trait diversity to ecological functions such as pollination, seed dispersal and predation (Şekercioğlu, 2006).

### Further directions

Analyses of individual islands could test whether archipelago-level patterns also occur among species that coexist locally. Behavioural traits, physiological tolerances and intraspecific variation would capture aspects of functional diversity beyond the external measurements used here. Environmental conditions and phylogenetic relationships may help explain why endemic species span much of the native trait space in some avifaunas but occupy a restricted part in others (Matthews et al., 2023; Sato et al., 2020). Better coverage of small radiations and more geographically balanced fossil records would allow comparisons across a wider range of assemblages.

## Conclusions

In the global analysis of all birds, extant archipelago endemics occupy a narrower range of trait combinations than expected from their species richness; endemic passerines span much of the functional variation shown in the ordination of native island passerines. In Hawaii, archipelago endemics in the all-bird analysis still occupied significantly less trait space than expected after the inclusion of selected extinct species, suggesting that these species losses alone cannot explain the restricted trait space of surviving endemics. Selective extinction may nevertheless have contributed to the low functional dispersion of Hawaiian radiation-derived endemics. Globally, archipelago endemics derived from the documented radiations occupy less of the endemic trait space than expected given their species richness, yet on oceanic islands radiations can supply most or all of an archipelago’s endemic birds. Conserving extant endemics is therefore important for retaining the diversity of feeding and movement traits in native island avifaunas.

## Acknowledgements and Funding

We thank Katja Jälke and Nicolas Willems for their valuable research assistance with literature screening and data compilation. This work was supported by the DynaCom Research Unit, funded by the German Research Foundation (DFG; FOR 2716; grants HO 3952/3-2). S.A.F. gratefully acknowledges support from iDiv, funded by the German Research Foundation (DFG; FZT 118, 202548816), and from the Leibniz Competition of the Leibniz Association (P52/2017).

## Author contributions

Jan Bernhard Kalusche led the conceptualisation and methodology, and was primarily responsible for data curation, formal analysis, visualisation, and writing the original draft, as well as reviewing and editing it. Luís Valente contributed to the conceptualisation and methodology, as well as to the data curation, formal analysis and visualisation, and review and editing. Christian Hof contributed equally to funding acquisition, and to conceptualisation and methodology. He also supported data curation and contributed to review and editing. Susanne A. Fritz contributed equally to the funding acquisition, and to the conceptualisation and methodology. She also supported the formal analysis and visualisation, and contributed to the writing, review and editing.

## Use of generative AI

During the preparation and revision of this manuscript in 2026, the authors used ChatGPT (OpenAI) for language editing throughout the manuscript and assistance with troubleshooting R code. All AI-assisted outputs were reviewed and, where necessary, revised by the lead author. The scientific content, methodological decisions and interpretation of the results were developed by the authors, who take full responsibility for the final manuscript.

## Data and Code Availability Statement

The Supporting Information and electronic supplementary data are available from the corresponding author upon reasonable request, subject to applicable third-party data restrictions. The data subset and R code required to reproduce the analyses, tables and figures reported in this study will be archived in a stable public repository upon acceptance of the manuscript. Third-party datasets used in the study are available from the original sources cited in the manuscript and Supporting Information.

## References

Andersson, M. (1982). Female choice selects for extreme tail length in a widowbird. Nature, 299, 818–820. 10.1038/299818a0

Barajas Barbosa, M. P., Craven, D., Weigelt, P., Denelle, P., Otto, R., Díaz, S., … Kreft, H. (2023). Assembly of functional diversity in an oceanic island flora. Nature, 619, 545–550. 10.1038/s41586-023-06305-z

Bastidas-Urrutia, A. M., Biber, M. F., Böhning-Gaese, K., Fritz, S. A., Kreft, H., Tobias, J. A., … Hof, C. (2025). Species traits and island biogeography: Wing metrics linked to avian dispersal ability predict species occurrence on remote islands worldwide. Journal of Biogeography, 52, 350–361. 10.1111/jbi.15038

Bates, D., Mächler, M., Bolker, B., & Walker, S. (2015). Fitting linear mixed-effects models using lme4. Journal of Statistical Software, 67(1), 1–48. 10.18637/jss.v067.i01

Bauer, B., Kleyer, M., Albach, D. C., Blasius, B., Brose, U., Ferreira-Arruda, T., … Hillebrand, H. (2021). Functional trait dimensions of trophic metacommunities. Ecography, 44, 1486–1500. 10.1111/ecog.05869

BirdLife International. (2025). BirdLife DataZone. Retrieved from https://datazone.birdlife.org/dataset-information

Birds of the World. (2025). *Birds of the World*. Ithaca, NY: Cornell Lab of Ornithology. Retrieved from https://birdsoftheworld.org/bow/home

Blonder, B., Morrow, C. B., Maitner, B., Harris, D. J., Lamanna, C., Violle, C., … Kerkhoff, A. J. (2018). New approaches for delineating n-dimensional hypervolumes. Methods in Ecology and Evolution, 9, 305–319. 10.1111/2041-210X.12865

Cardoso, P., Rigal, F., & Carvalho, J. C. (2015). BAT – Biodiversity Assessment Tools, an R package for the measurement and estimation of alpha and beta taxon, phylogenetic and functional diversity. Methods in Ecology and Evolution, 6, 232–236. 10.1111/2041-210X.12310

Dehling, D. M., Fritz, S. A., Töpfer, T., Päckert, M., Estler, P., Böhning-Gaese, K., & Schleuning, M. (2014). Functional and phylogenetic diversity and assemblage structure of frugivorous birds along an elevational gradient in the tropical Andes. Ecography, 37, 1047–1055. 10.1111/ecog.00623

Dufour, P., Sayol, F., Steinbauer, M. J., Cooke, R., & Faurby, S. (2024). Niche filling predicts evolutionary trajectories in insular bird communities. Functional Ecology, 38, 2636–2647. 10.1111/1365-2435.14675

Grant, P. R., & Grant, B. R. (2006). Evolution of character displacement in Darwin’s finches. Science, 313, 224–226. 10.1126/science.1128374

Illera, J. C., Rando, J. C., Melo, M., Valente, L., & Stervander, M. (2024). Avian island radiations shed light on the dynamics of adaptive and nonadaptive radiation. Cold Spring Harbor Perspectives in Biology, 16, a041451. 10.1101/cshperspect.a041451

Lleonart, J., Salat, J., & Torres, G. J. (2000). Removing allometric effects of body size in morphological analysis. Journal of Theoretical Biology, 205, 85–93. 10.1006/jtbi.2000.2043

Losos, J. B., & Ricklefs, R. E. (2009). Adaptation and diversification on islands. Nature, 457, 830–836. 10.1038/nature07893

Lovette, I. J., Bermingham, E., & Ricklefs, R. E. (2002). Clade-specific morphological diversification and adaptive radiation in Hawaiian songbirds. Proceedings of the Royal Society B: Biological Sciences, 269, 37–42. 10.1098/rspb.2001.1789

Maire, E., Grenouillet, G., Brosse, S., & Villéger, S. (2015). How many dimensions are needed to accurately assess functional diversity? A pragmatic approach for assessing the quality of functional spaces. Global Ecology and Biogeography, 24, 728–740. 10.1111/geb.12299

Mammola, S., & Cardoso, P. (2020). Functional diversity metrics using kernel density n-dimensional hypervolumes. Methods in Ecology and Evolution, 11, 986–995. 10.1111/2041-210X.13424

Mason, N. W. H., Mouillot, D., Lee, W. G., & Wilson, J. B. (2005). Functional richness, functional evenness and functional divergence: The primary components of functional diversity. Oikos, 111, 112–118. 10.1111/j.0030-1299.2005.13886.x

Matthews, T. J., Sayol, F., Soares, F. C., Heinen, J. H., Chu, O., Martínez-Rubio, N., … Faurby, S. (2026). Emergent patterns of island biodiversity in the Anthropocene. Science Advances, 12, eaee1788. 10.1126/sciadv.aee1788

Matthews, T. J., Triantis, K. A., Wayman, J. P., Martin, T. E., Hume, J. P., Cardoso, P., … Sayol, F. (2024). The global loss of avian functional and phylogenetic diversity from anthropogenic extinctions. Science, 386, 55–60. 10.1126/science.adk7898

Matthews, T. J., Wayman, J. P., Cardoso, P., Sayol, F., Hume, J. P., Ulrich, W., … Triantis, K. A. (2022). Threatened and extinct island endemic birds of the world: Distribution, threats and functional diversity. Journal of Biogeography, 49, 1920–1940. 10.1111/jbi.14474

Matthews, T. J., Wayman, J. P., Whittaker, R. J., Cardoso, P., Hume, J. P., Sayol, F., … Rigal, F. (2023). A global analysis of avian island diversity–area relationships in the Anthropocene. Ecology Letters, 26, 965–982. 10.1111/ele.14203

McCoy, M. W., Bolker, B. M., Osenberg, C. W., Miner, B. G., & Vonesh, J. R. (2006). Size correction: Comparing morphological traits among populations and environments. Oecologia, 148, 547–554. 10.1007/s00442-006-0403-6

Phipson, B., & Smyth, G. K. (2010). Permutation P-values should never be zero: Calculating exact P-values when permutations are randomly drawn. Statistical Applications in Genetics and Molecular Biology, 9, Article 39. 10.2202/1544-6115.1585

Pigot, A. L., Sheard, C., Miller, E. T., Bregman, T. P., Freeman, B. G., Roll, U., … Tobias, J. A. (2020). Macroevolutionary convergence connects morphological form to ecological function in birds. Nature Ecology & Evolution, 4, 230–239. 10.1038/s41559-019-1070-4

Ponti, R., Leitão, A. V., Doutrelant, C., & Covas, R. (2025). Morphological evolution in island birds is associated with more terrestrial lifestyles and a lower number of raptors and intra-family competitors. Global Ecology and Biogeography, 34, e70144. 10.1111/geb.70144

R Core Team. (2026). *R: A language and environment for statistical computing*. Vienna, Austria: R Foundation for Statistical Computing. https://www.R-project.org/

Reddy, S., Driskell, A., Rabosky, D. L., Hackett, S. J., & Schulenberg, T. S. (2012). Diversification and the adaptive radiation of the vangas of Madagascar. Proceedings of the Royal Society B: Biological Sciences, 279, 2062–2071. 10.1098/rspb.2011.2380

Rundell, R. J., & Price, T. D. (2009). Adaptive radiation, nonadaptive radiation, ecological speciation and nonecological speciation. Trends in Ecology & Evolution, 24, 394–399. 10.1016/j.tree.2009.02.007

Sato, E., Kusumoto, B., Şekercioğlu, Ç. H., Kubota, Y., & Murakami, M. (2020). The influence of ecological traits and environmental factors on the co-occurrence patterns of birds on islands worldwide. Ecological Research, 35, 394–404. 10.1111/1440-1703.12103

Sayol, F., Cooke, R. S. C., Pigot, A. L., Blackburn, T. M., Tobias, J. A., Steinbauer, M. J., … Faurby, S. (2021). Loss of functional diversity through anthropogenic extinctions of island birds is not offset by biotic invasions. Science Advances, 7, eabj5790. 10.1126/sciadv.abj5790

Sayol, F., Wayman, J. P., Dufour, P., Martin, T. E., Hume, J. P., Jørgensen, M. W., … Matthews, T. J. (2024). AVOTREX: A global dataset of extinct birds and their traits. Global Ecology and Biogeography, 33, e13927. 10.1111/geb.13927

Sayre, R., Noble, S., Hamann, S. L., Smith, R. A., Wright, D. J., Breyer, S. P., … Reed, A. (2019). A new 30 meter resolution global shoreline vector and associated global islands database for the development of standardized ecological coastal units. Journal of Operational Oceanography, 12, S47–S56. 10.1080/1755876X.2018.1529714

Schrader, J., Wright, I. J., Kreft, H., Dixon, K., Gallagher, R. V., Andrew, S. C., … Westoby, M. (2024). Trait filtering in island floras: A conceptual framework. Journal of Biogeography, 51, 1596–1606. 10.1111/jbi.14703

Şekercioğlu, Ç. H. (2006). Increasing awareness of avian ecological function. Trends in Ecology & Evolution, 21, 464–471. 10.1016/j.tree.2006.05.007

Silverman, B. W. (1986). *Density estimation for statistics and data analysis*. London, UK: Chapman & Hall.

Soares, F. C., de Lima, R. F., Palmeirim, J. M., Cardoso, P., & Rodrigues, A. S. L. (2022). Combined effects of bird extinctions and introductions in oceanic islands: Decreased functional diversity despite increased species richness. Global Ecology and Biogeography, 31, 1172–1183. 10.1111/geb.13494

Stroud, J. T., & Losos, J. B. (2016). Ecological opportunity and adaptive radiation. Annual Review of Ecology, Evolution, and Systematics, 47, 507–532. 10.1146/annurev-ecolsys-121415-032254

Sullivan, B. L., Wood, C. L., Iliff, M. J., Bonney, R. E., Fink, D., & Kelling, S. (2009). eBird: A citizen-based bird observation network in the biological sciences. Biological Conservation, 142, 2282–2292. 10.1016/j.biocon.2009.05.006

Tobias, J. A., Sheard, C., Pigot, A. L., Devenish, A. J. M., Yang, J., Sayol, F., … Schleuning, M. (2022). AVONET: Morphological, ecological and geographical data for all birds. Ecology Letters, 25, 581–597. 10.1111/ele.13898

Triantis, K. A., Rigal, F., Whittaker, R. J., Hume, J. P., Sheard, C., Poursanidis, D., … Tobias, J. A. (2022). Deterministic assembly and anthropogenic extinctions drive convergence of island bird communities. Global Ecology and Biogeography, 31, 1741–1755. 10.1111/geb.13556

USGS. (2018). Global Islands (USGS, ESRI, UNEP-WCMC). UNEP-WCMC Resources. https://resources.unep-wcmc.org/products/f98e179ec3f448e59dfe9bda248ff4b6

Valente, L., Etienne, R. S., & Garcia-R, J. C. (2019). Deep macroevolutionary impact of humans on New Zealand’s unique avifauna. Current Biology, 29, 2563–2569.e4. 10.1016/j.cub.2019.06.058

Valente, L., Phillimore, A. B., Melo, M., Warren, B. H., Clegg, S. M., Havenstein, K., … Etienne, R. S. (2020). A simple dynamic model explains the diversity of island birds worldwide. Nature, 579, 92–96. 10.1038/s41586-020-2022-5

Villéger, S., Mason, N. W. H., & Mouillot, D. (2008). New multidimensional functional diversity indices for a multifaceted framework in functional ecology. Ecology, 89, 2290–2301. 10.1890/07-1206.1

Weigelt, P., Jetz, W., & Kreft, H. (2013). Bioclimatic and physical characterization of the world’s islands. Proceedings of the National Academy of Sciences of the United States of America, 110, 15307–15312. 10.1073/pnas.1306309110

Weigelt, P., König, C., & Kreft, H. (2020). GIFT – A Global Inventory of Floras and Traits for macroecology and biogeography. Journal of Biogeography, 47, 16–43. 10.1111/jbi.13623

Whittaker, R. J., Rigal, F., Borges, P. A. V., Cardoso, P., Terzopoulou, S., Casanoves, F., … Triantis, K. A. (2014). Functional biogeography of oceanic islands and the scaling of functional diversity in the Azores. Proceedings of the National Academy of Sciences of the United States of America, 111, 13709–13714. 10.1073/pnas.1218036111

